# Pooling and layer choice in protein language models: a case study on homology

**DOI:** 10.64898/2026.12.15.774151

**Authors:** Hugo Breton, Marie Szafranski, Guillaume Gautreau, Christophe Ambroise

## Abstract

Protein language models represent a protein sequence as an ordered set of vectors, one per amino acid. To compare proteins, these sets are often aggregated into a single vector, which is easier to use but may discard useful information. We compare aggregation methods that progressively retain more information: a pooled vector, a few representative vectors, an unordered distribution of the embeddings, and the complete set compared by alignment (dynamic time warping, DTW). We evaluated these methods using the last layer of ESM-2, ProtT5 and ESM C 600M, which is the usual choice, and each of the other layers, on three datasets: the separation of universal single-copy genes from 23 bacterial genomes into families, homology search on SCOPe40, and the correlation with structural and sequence similarity on four proteomes. Using the last layer, only DTW comes close to structural tools: with ProtT5, it reaches a mean sensitivity of 0.48 on SCOPe40, where Foldseek obtains 0.50, while pooled vectors reach at most 0.23. An intermediate layer greatly improves every aggregation method: the sensitivity of average pooling is multiplied by 2.1 to 12.1. DTW remains the best method and reaches the level of Foldseek (0.53 with ProtT5). On the three datasets, changing the aggregation method or the layer improves the results and combining both improves them further.

**Key Messages:**

- The intermediate layers of the three models retain the homology signal better than their last layer: with average pooling on SCOPe40, the mean sensitivity is multiplied by a factor of 2.1 to 12.1 depending on the model.
- Dynamic time warping is the best aggregation method tested, both at the last layer and at intermediate layers. Compared with average pooling at the last layer, it multiplies the mean sensitivity on SCOPe40 by 1.6 to 4.5 depending on the model when it uses the last layer, and by 2.4 to 14.2 when it uses its best layer.
- Choosing the best layer matters as much as choosing the aggregation method, and once this layer is known, it has no additional computational cost, whereas dynamic time warping needs about 6 000 times more operations than pooling.

## 1 Introduction

Protein language models (PLMs), including the ESM series [3, 5, 14] and ProtT5 [4], learn contextual representations from large collections of unlabelled amino-acid sequences. Each of these models encodes a protein *P* = (*r*_1_, …, *r*_*n*_), a sequence of *n* residues *r*_*i*_ taken from the 20-letter amino-acid alphabet, as

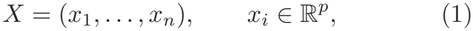

where each vector *x*_*i*_ describes one residue in the context of the complete sequence.

PLM embeddings are used in various ways: to predict molecular function better than hand-crafted features [30], to transfer Gene Ontology annotations [15], to assign CATH superfamilies to sequences with low identity to annotated ones [20], to serve as node features in protein-protein interaction graphs [1], or to build pangenomes [13].

In most of these applications, each protein is represented by a single vector. Average pooling is the usual way to obtain it: it requires very little computation, it gives a vector of the same size whatever the length of the protein, and it is easy to understand and to implement. However, it strongly reduces the information produced by the PLM. It assumes that the mean of the residue vectors holds most of the information, and that their distribution or their order matters little, or is too complex to take into account.

The embeddings of two proteins may share the same mean while differing in the spread, multimodality or order of their residue vectors. Sliced-Wasserstein embedding (SWE) [17] retains information about the distribution of the residue vectors, through the quantiles of their projections on a set of directions, while still producing a fixed-size representation. Like pooling, however, it ignores residue order.

Other methods for aggregating embeddings have already been tested: BoM-Pooling averages the residues within local windows before an attention layer [8], and Pool PaRTI weights the residues by a PageRank run on the attention maps of the model [26]. These methods are more elaborate than average pooling, but they still represent the protein by a single vector, which says little about the distribution of the residues and ignores their order.

A recent method, ARIES [7], applies dynamic time warping to the residue embeddings of PLMs to build multiple sequence alignments. Taking residue order into account in this way improves its performance at low sequence identity.

The aim of this article is to answer a task-dependent question: *which information from the embeddings must be kept, and how should it be aggregated, to obtain a reliable biological comparison?*

To answer this question, we compare four levels of aggregation, each representing the complete embedding produced by the PLM a little more faithfully. The first uses a pooled vector, the second selects a few weighted representative vectors, the third compares the distributions of the residue embeddings, and the last aligns the embeddings with dynamic time warping (DTW) (Figure 1A).

**Figure 1:**
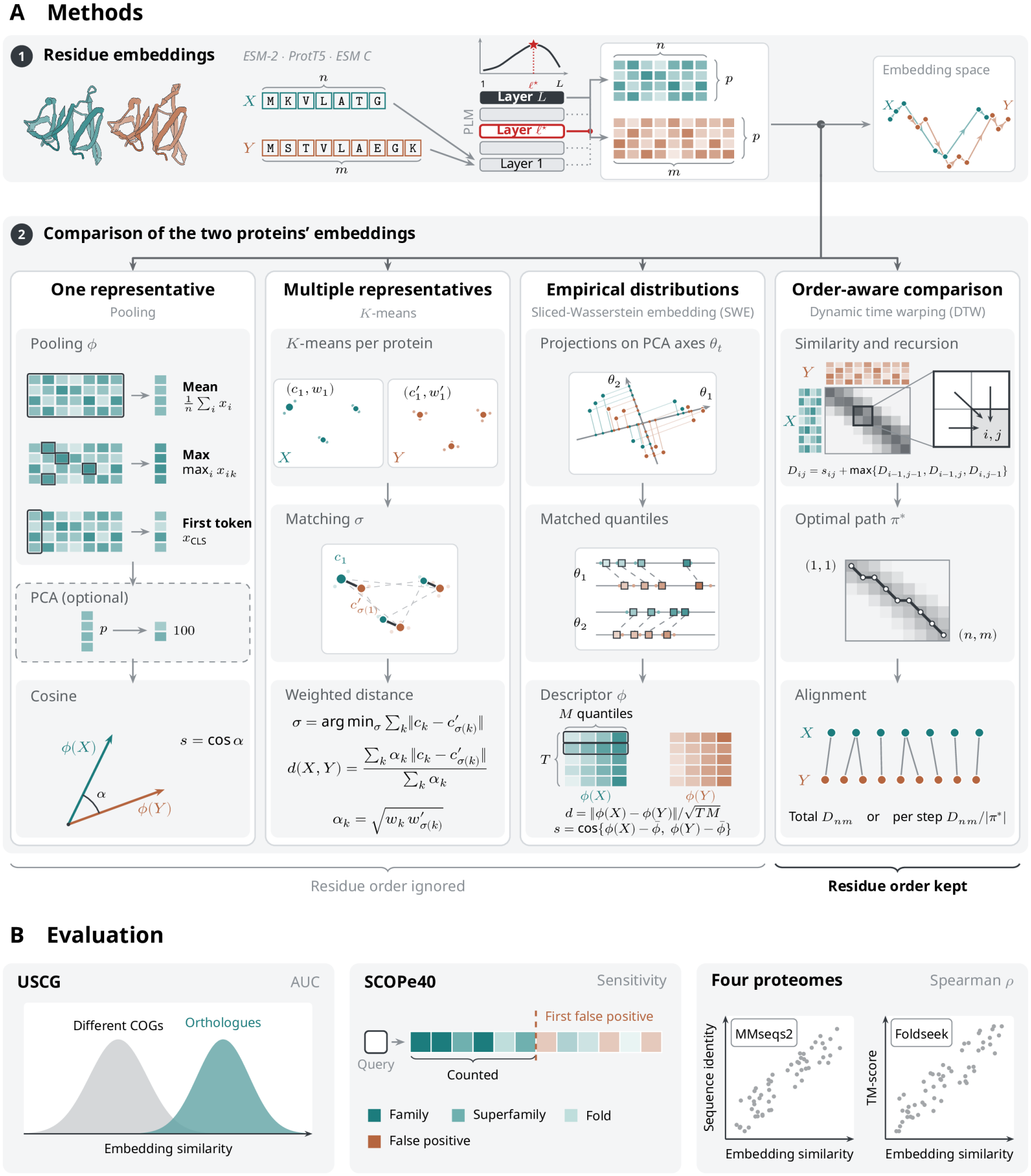
Comparison methods and their evaluation. (A) Step 1. The sequences of two proteins *X* and *Y* are encoded by a protein language model (ESM-2, ProtT5 or ESM C). Every layer gives one *p*-dimensional embedding per residue and all of them are evaluated (dotted): the last layer *L* is the usual choice, and the best layer *l*^⋆^ (red), chosen on half of each dataset, is the one at which a measure peaks (sketch above the model). Each protein then forms a point cloud in the embedding space. Step 2. The two embedding sets are compared by four methods, one per level of Section 2 (column titles). Pooling summarises each protein as a single vector (average, max or first token) and compares the two vectors by cosine similarity. *K*-means summarises each protein by *K* weighted centroids, matches them one to one and computes a weighted distance or cosine. SWE projects the embeddings onto *T* directions, takes *M* quantiles per direction and compares the resulting descriptors. DTW finds the optimal monotonic alignment of the residues in the similarity matrix, and keeps its total score or its score per step. Only DTW uses residue order. (B) Evaluation datasets. USCG: universal single-copy genes; the AUC measures whether orthologues score higher than pairs of different COGs. SCOPe40: for each query, sensitivity counts the targets of the same family, superfamily or fold ranked before the first false positive. Four proteomes: Spearman correlation between embedding similarity and sequence identity (MMseqs2) or TM-score (Foldseek).

These four levels were tested, without training any component, on three PLMs, ESM-2 650M [14], ProtT5 [4] and ESM C 600M [3, 5], and on three datasets (Figure 1B). The universal single-copy genes (USCG) [22] are used to check that the measures separate very different gene families. SCOPe40 [6], which classifies protein domains hierarchically, is used to test homology search; it is the benchmark of Foldseek and LoL-align [23, 28]. The last dataset contains the proteomes of four distant organisms and is used to measure the agreement of the measures with structural and sequence similarity. The models were evaluated with the embeddings of their final layer, as is usually done, but also with those of every intermediate layer of the three models, with normalisation, to see to what extent these layers retain more structural information, as has already been shown [10, 27]. The best layer and the variant of each level were chosen on one half of each dataset and evaluated on the other half.

## 2 A hierarchy of aggregation methods

Let *X* = (*x*_1_, …, *x*_*n*_) and *Y* = (*y*_1_, …, *y*_*m*_) be the residue embeddings of two proteins. In the embedding space, each protein is a cloud of points in ℝ^*p*^, and the size of the cloud varies with protein length. The four levels below differ in what they preserve: a single representative, several representatives, the distribution, or the residue order (Figure 1A, step 2).

### 2.1 Level 1: one representative

A pooling map *ϕ* reduces each protein from an ordered sequence of vectors to a single vector. Typical choices are the embedding of the CLS token (a special token placed at the start of the sequence), the average of the residue embeddings, *ϕ*_avg_(*X*) = *n*^−1^ Σ_*i*_ *x*_*i*_, and the coordinate-wise maximum of the residue embeddings, *ϕ*_max_(*X*) = (max_*i*_ *x*_*i*1_, …, max_*i*_ *x*_*ip*_). Since ProtT5 has no CLS token, the embedding of its first residue is used instead. These pooled representations are then compared using a standard distance:

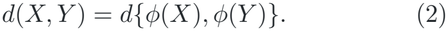

This method is simple and its cost is linear in sequence length, but it does not take into account the length of the protein, the spread of its residues in the embedding space or their order (Figure 1A, first column).

### 2.2 Level 2: multiple representatives

Another approach is to use multiple representative vectors instead of a single one. Applying the *K*-means algorithm to the point-cloud representation of each protein yields *K* representative vectors *C*_*X*_ = {*c*_1_, …, *c*_*K*_}. The representatives of two proteins are matched one to one by an optimal assignment, and the matched pairs are compared by a distance or a cosine similarity, which can be weighted by the cluster proportions *w*_*k*_ (Figure 1A, second column). Each protein is thus described by several vectors, which keep more information about the distribution of its residues than a single vector. However, this approach still ignores the order of the residues, and its results depend on the chosen value of *K* and on the initialisation of the clustering.

### 2.3 Level 3: empirical distributions

The complete unordered cloud can be represented as an empirical measure,

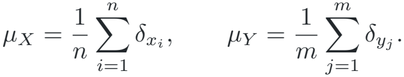

To compare two distributions, one solution is to use the Wasserstein distance, which corresponds to the minimum cost of moving each residue of one protein onto the residues of the other protein in the embedding space. This solution therefore amounts to solving an optimal transport problem for each pair of proteins, which is more costly than the previous methods but retains more information about the distributions.

SWE [17] first projects the residue embeddings onto *T* directions *θ*_1_, …, *θ*_*T*_. On each direction *t*, the projected values 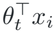 are sorted and summarised by *M* quantiles *q*_*t*1_(*X*), …, *q*_*tM*_ (*X*). In its original form, the descriptor of a protein is

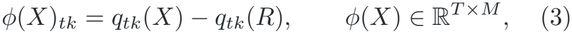

where *R* is a reference set of points, so that *ϕ*(*X*) describes how the reference must be moved onto the protein along each direction. Its size does not depend on the length of the protein, and the distance between two descriptors approximates the sliced Wasserstein distance, the average of the one-dimensional Wasserstein distances over the directions:

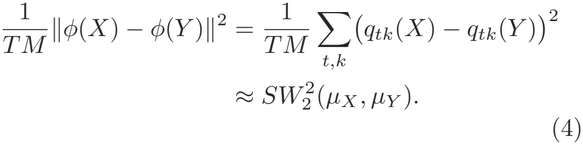

The descriptor keeps the spread and the modes of the residue distribution but, like the previous levels, ignores residue order. NaderiAlizadeh and Singh [18] applied SWE to protein language model embeddings, with learned directions and a learned reference.

We use a frozen SWE, in which nothing is learned: the directions are the first principal axes of a sample of residue embeddings, and the descriptor of a protein consists of its quantiles along these directions, *ϕ*(*X*)_*tk*_ = *q*_*tk*_(*X*) (Figure 1A, third column). Since the reference term cancels in the difference between the descriptors of *X* and *Y*, the distance between them still gives the estimate of Eq. (4). A frozen SWE has already been used to compare orthologues [24], and EvoPool learns an SWE without task labels, by pooling each protein against the embeddings of its homologues [19].

### 2.4 Level 4: order-aware comparison

As residue order can carry useful information, one option for comparing the embedding sequences of two proteins is dynamic time warping (DTW), which matches residues while preserving their order. An admissible path is a sequence of matched residue pairs that starts at (1, 1), ends at (*n, m*), and advances by one of three steps, (*i*_*k*+1_ − *i*_*k*_, *j*_*k*+1_ − *j*_*k*_) ∈ {(1, 0), (0, 1), (1, 1)} : a diagonal step matches the next residue of each protein, and a horizontal or vertical step matches the same residue of one protein with the next residue of the other. Such a path is monotone, so residue order is respected, and it visits every residue of both proteins at least once; there are no gaps, and an insertion is absorbed by matching one residue with several consecutive residues of the other protein. We write *A*(*n, m*) for the set of such paths and |*π*| for the number of matched pairs in a path *π*. Given a similarity *s* between residue embeddings, DTW finds the path of maximal total similarity:

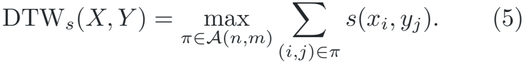

We use two similarities,

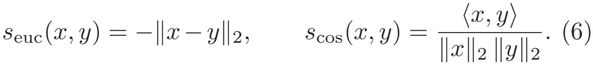

Each similarity gives two scores: the total DTW_*s*_(*X, Y*), and the score per step DTW_*s*_(*X, Y*)/ |*π*^∗^|, where *π*^∗^ is the optimal path; the score per step removes most of the dependence of the total on protein length (Figure 1A, fourth column). Computing the similarity matrix costs *O*(*nmp*) and the dynamic program *O*(*nm*) in time and memory, whatever the lengths of the two proteins.

Aligning residue embeddings by dynamic programming is not new: the soft alignment of Bepler and Berger [2], embedding-based alignment [21], pLM-BLAST [11], PLMAlign [16] and ARIES [7] use it to detect structural similarity or to build alignments in the twilight zone.

## 3 Materials and methods

### 3.1 Datasets and evaluation criteria

#### Universal single-copy genes

As a floor test, we built a set of well-separated gene families from the 120 bacterial single-copy marker genes of Parks et al. [22], using the identifiers of clusters of orthologous groups (COGs) given by Wang et al. [31].

We searched each COG in 23 UniProt reference proteomes spanning 22 bacterial phyla, using the eggNOG cross-references of UniProt, and retained it in a genome only when exactly one protein carried it. The resulting set contains 2 399 proteins covering all 120 COGs, 41 of which are present in all 23 genomes. Proteins assigned to the same COG are treated as orthologues, which gives 23 786 orthologous pairs. We computed every measure on all 2 876 401 protein pairs. The 120 COGs are split into 60 tuning and 60 held-out COGs, fixed before the analysis; a pair belongs to a half only when both its proteins do, which leaves 681 528 held-out pairs, 11 397 of them orthologous. On this set, each measure is scored by the area under the ROC curve (AUC) that separates pairs of the same COG from pairs of different COGs, computed on all pairs of the held-out COGs; for the search tools, the pairs without a hit are ranked last, tied.

#### SCOPe40

We used the SCOPe40 benchmark of Foldseek and LoL-align [23, 28]. It contains 11 211 domains from SCOPe 2.01 [6], clustered at 40% sequence identity. SCOPe groups domains into families, whose members share clear sequence similarity, superfamilies, whose members probably share a common ancestor despite low sequence identity, and folds, whose members share only their structural arrangement. Of the domains, 3 566 serve as queries, and each query is searched against all domains. The 92 folds that contain queries are split into 46 tuning folds (2 033 queries) and 46 held-out folds (1 533 queries), fixed before the analysis; splitting by whole folds ensures that no held-out query has a homologue among the tuning queries. A target counts as a true positive at the family level when it belongs to the family of the query, at the superfamily level when it shares the superfamily but not the family, and at the fold level when it shares the fold but not the superfamily. Targets from a different fold are counted as false positives.

For each query and each SCOPe level, the *sensitivity up to the first false positive* is the fraction of the true positives of that level ranked above the first false positive; it is averaged over queries, and the mean of the three levels serves as a single summary, as in Foldseek and LoL-align [23, 28].

Embedding-based measures are compared with six search tools: MMseqs2 [25], which aligns sequences; Foldseek [28], which searches structures encoded in a structural alphabet; its TM-align mode; TM-align [32], which superposes structures; DALI [9], which compares the internal distance matrices of structures; and LoL-align [23], which aligns structures without superposing them, by iteratively maximising a local log-odds score of homology computed from intra-protein C-alpha distances. For TM-align and DALI, we used the results published with the Foldseek benchmark [28].

#### Four proteomes

Proteins of *Escherichia coli* K-12 MG1655 (taxID 83333), *Bacillus subtilis* 168 (taxID 224308), *Methanocaldococcus jannaschii* DSM 2661 (taxID 243232; an archaeon) and *Saccharomyces cerevisiae* S288C (taxID 559292) were collected from UniProt, keeping only proteins whose AlphaFold model [29] has a mean pLDDT above 90.

The dataset comprises 7 478 proteins, that is, 27 956 503 protein pairs. Every measure is computed on the 913 505 pairs with a hit in MMseqs2 or Foldseek, which have reference values, and on one million random pairs without a hit, which serve as negatives when separating structurally similar pairs from unrelated ones. The proteins of each species are split into two halves, fixed before the analysis; the held-out half contains 480 039 of these pairs. The structural reference is the global TM-score of the Foldseek alignment, defined as the maximum of the TM-scores in the two possible directions, and the sequence reference is the identity of the MMseqs2 alignment; both are kept only when the alignment covers more than 20% of both proteins of the pair.

Agreement with these references is measured by the Spearman rank correlation, which allows measures on different scales to be compared, over all pairs of the held-out half with a reference value (181 390 with a TM-score and 11 286 with a sequence identity). An AUC also measures how well each measure separates the pairs with a TM-score above 0.5 from the random pairs.

### 3.2 Protein language models

We used ESM-2 650M [14], ProtT5 [4] and ESM C 600M [3, 5], whose residue embeddings have *p* = 1 280, 1 024 and 1 152 dimensions. All methods use the output of the final layer of each model, as is common practice. The effect of the layer is studied by computing every measure at each layer of the three models, after applying the final normalisation of the model to the hidden states of that layer. For each model, level and dataset, the best layer is chosen together with the variant on the tuning half of that dataset (Section 3.3), among the normalised hidden states. Sequences were truncated to 1 022 residues for ESM-2 and to 2 046 for ESM C, the context lengths of the two models, and left untruncated for ProtT5.

### 3.3 Similarity measures

The measures of each level are defined in Section 2; this section only gives their implementation details.

- *Level 1*. The average-pooled, max-pooled and first-token vectors are compared by cosine similarity, both as they are and after projection onto the first 100 principal components of the pooled vectors of the dataset (PCA100).
- *Level 2*. The residues of each protein are grouped into *K* = 3 clusters by *K*-means. The centroids of two proteins are matched one to one by an optimal assignment, then compared by weighted Euclidean distance, weighted cosine or mean cosine, the weights being the cluster proportions.
- *Level 3*. The SWE directions are the first 64 principal axes of 100 000 residues drawn from the dataset, with 16 quantiles per direction. Two descriptors are compared by the distance of Eq. (4), by the same distance on the shape of each slice only, its quantiles being centred on their mean, or after whitening (each slice divided by the standard deviation of the residues along its axis), and by the cosine of the descriptors centred on their mean.
- *Level 4*. DTW (Eq. (5)) is computed with the Euclidean and cosine similarities of Eq. (6), keeping both the total score and the score per step.

Most levels thus offer several variants. In the Results, each level is represented, for each model and each criterion, by one variant, chosen without using the evaluation data. Each dataset is split into a tuning half and a held-out half, fixed before the analysis (Section 3.1). For each model, level and criterion, the variant with the best value on the tuning half is retained, and all results, those of the search tools included, are reported on the held-out half only.

## 4 Results

### 4.1 Single-copy genes: separating gene families

Before ranking homologues, a measure should at least separate unrelated gene families. On the single-copy genes, the search tools separate pairs of the same COG from pairs of different COGs almost perfectly (Table 1 and top row of Figure 2). DTW with the score per step is slightly above the search tools with the three models (0.995 to 0.999 for its selected variant), whereas pooled vectors, *K*-means centroids and SWE descriptors pass this test less consistently, with AUC between 0.75 and 0.98 for their selected variants and the lowest values for ESM C. Pooled vectors of ESM-2 and ProtT5 reach the level of Foldseek (0.98), while *K*-means and SWE remain below pooling for the three models. The total score of DTW, which grows with the length of the proteins, separates the families much less well (0.83 to 0.91 for its selected variant), down to 0.56 with the cosine similarity. It is, however, the variant that ranks homologues best on SCOPe40 for ESM-2 and ESM C (Table 2): the variant that ranks homologues best is not the one that best separates gene families. At the best layer, every level separates the COGs with an AUC of 0.998 to 1.000. The few remaining errors come mostly from two proteins whose annotation is doubtful, from proteins of atypical length and from paralogous COGs (Supplementary Section S3), so that the differences between levels above 0.999, such as the slight advantage of SWE, are not meaningful.

**Table 1:** Single-copy genes, final layer: AUC separating pairs of the same COG from pairs of different COGs (681 528 pairs of the 60 held-out COGs). For each level and each model, variant chosen on the 60 tuning COGs; for DTW, the score per step, the variant retained for the three models, and the total score are both shown.

| Level | ESM-2 | ProtT5 | ESM C |
|---|---|---|---|
| 1. Pooling | 0.982 | 0.980 | 0.882 |
| 2. *K*-means | 0.869 | 0.935 | 0.750 |
| 3. SWE | 0.915 | 0.919 | 0.820 |
| 4. DTW, per step | 0.997 | 0.999 | 0.995 |
| 4. DTW, total | 0.874 | 0.914 | 0.826 |
| LoL-align | 0.988 |  |  |
| Foldseek | 0.980 |  |  |
| MMseqs2 | 0.992 |  |  |

**Table 2:**
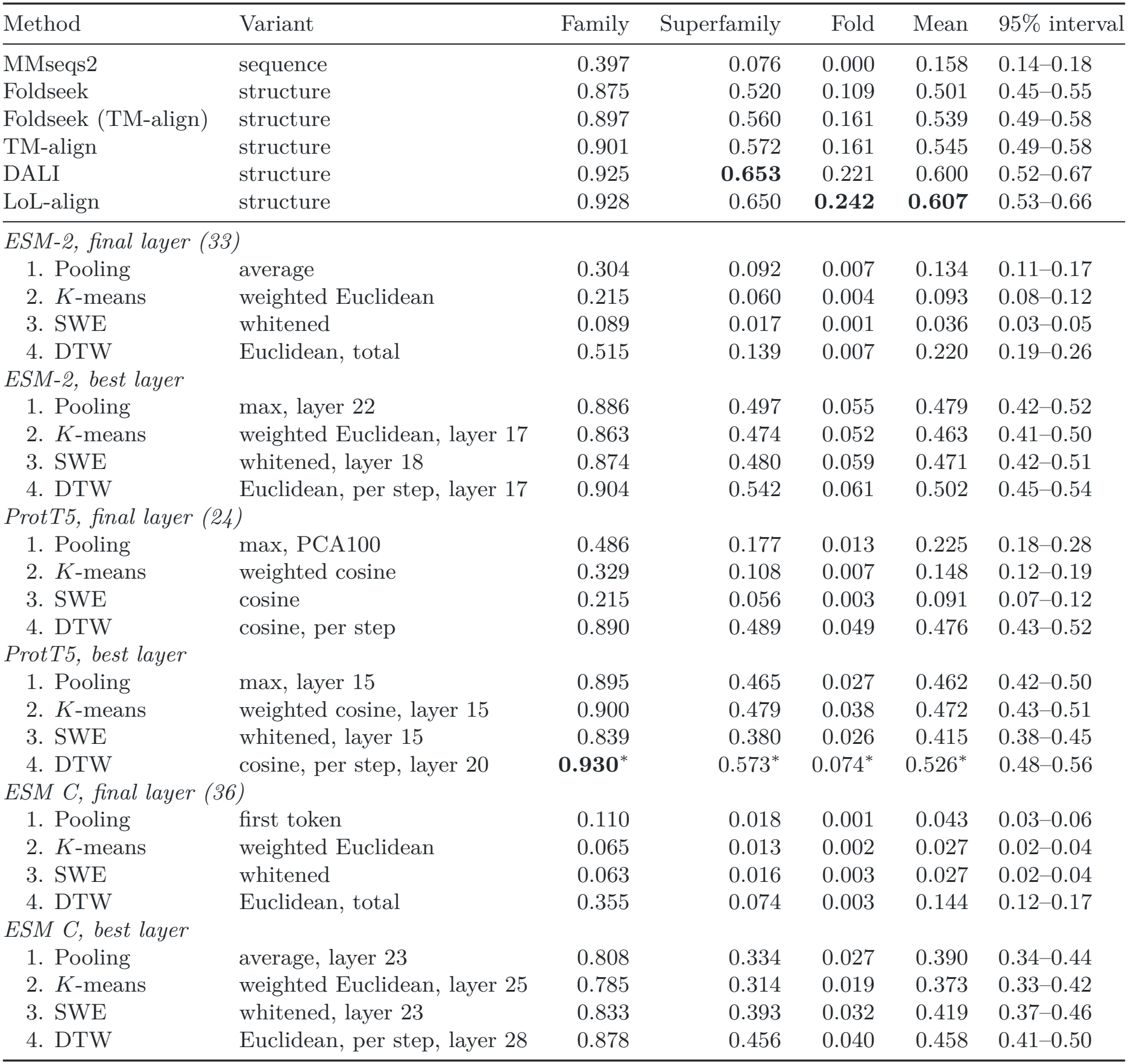
Homology search on SCOPe40 (1 533 held-out queries against 11 211 domains), at the final layer and at the best layer of each model and level (normalised hidden states, layer chosen on the tuning queries). Family, superfamily and fold: sensitivity up to the first false positive, averaged over the held-out queries; mean of the three levels with its 95% interval from a bootstrap over the held-out folds. For each model, variant of each level chosen on the 2 033 tuning queries (Section 3.3). TM-align and DALI: published results of the Foldseek study. In each column, bold: best of all methods; star: best embedding-based measure.

| Method | Variant | Family | Superfamily | Fold | Mean | 95% interval |
|---|---|---|---|---|---|---|
| MMseqs2 | sequence | 0.397 | 0.076 | 0.000 | 0.158 | 0.14–0.18 |
| Foldseek | structure | 0.875 | 0.520 | 0.109 | 0.501 | 0.45–0.55 |
| Foldseek (TM-align) | structure | 0.897 | 0.560 | 0.161 | 0.539 | 0.49–0.58 |
| TM-align | structure | 0.901 | 0.572 | 0.161 | 0.545 | 0.49–0.58 |
| DALI | structure | 0.925 | **0.653** | 0.221 | 0.600 | 0.52–0.67 |
| LoL-align | structure | 0.928 | 0.650 | **0.242** | **0.607** | 0.53–0.66 |
| *ESM-2, final layer (33)* |  |  |  |  |  |  |
| 1. Pooling | average | 0.304 | 0.092 | 0.007 | 0.134 | 0.11–0.17 |
| 2. *K*-means | weighted Euclidean | 0.215 | 0.060 | 0.004 | 0.093 | 0.08–0.12 |
| 3. SWE | whitened | 0.089 | 0.017 | 0.001 | 0.036 | 0.03–0.05 |
| 4. DTW | Euclidean, total | 0.515 | 0.139 | 0.007 | 0.220 | 0.19–0.26 |
| *ESM-2, best layer* |  |  |  |  |  |  |
| 1. Pooling | max, layer 22 | 0.886 | 0.497 | 0.055 | 0.479 | 0.42–0.52 |
| 2. *K*-means | weighted Euclidean, layer 17 | 0.863 | 0.474 | 0.052 | 0.463 | 0.41–0.50 |
| 3. SWE | whitened, layer 18 | 0.874 | 0.480 | 0.059 | 0.471 | 0.42–0.51 |
| 4. DTW | Euclidean, per step, layer 17 | 0.904 | 0.542 | 0.061 | 0.502 | 0.45–0.54 |
| *ProtT5, final layer (24)* |  |  |  |  |  |  |
| 1. Pooling | max, PCA100 | 0.486 | 0.177 | 0.013 | 0.225 | 0.18–0.28 |
| 2. *K*-means | weighted cosine | 0.329 | 0.108 | 0.007 | 0.148 | 0.12–0.19 |
| 3. SWE | cosine | 0.215 | 0.056 | 0.003 | 0.091 | 0.07–0.12 |
| 4. DTW | cosine, per step | 0.890 | 0.489 | 0.049 | 0.476 | 0.43–0.52 |
| *ProtT5, best layer* |  |  |  |  |  |  |
| 1. Pooling | max, layer 15 | 0.895 | 0.465 | 0.027 | 0.462 | 0.42–0.50 |
| 2. *K*-means | weighted cosine, layer 15 | 0.900 | 0.479 | 0.038 | 0.472 | 0.43–0.51 |
| 3. SWE | whitened, layer 15 | 0.839 | 0.380 | 0.026 | 0.415 | 0.38–0.45 |
| 4. DTW | cosine, per step, layer 20 | **0.930**<sup>\*</sup> | 0.573<sup>*</sup> | 0.074<sup>*</sup> | 0.526<sup>*</sup> | 0.48–0.56 |
| *ESM C, final layer (36)* |  |  |  |  |  |  |
| 1. Pooling | first token | 0.110 | 0.018 | 0.001 | 0.043 | 0.03–0.06 |
| 2. *K*-means | weighted Euclidean | 0.065 | 0.013 | 0.002 | 0.027 | 0.02–0.04 |
| 3. SWE | whitened | 0.063 | 0.016 | 0.003 | 0.027 | 0.02–0.04 |
| 4. DTW | Euclidean, total | 0.355 | 0.074 | 0.003 | 0.144 | 0.12–0.17 |
| *ESM C, best layer* |  |  |  |  |  |  |
| 1. Pooling | average, layer 23 | 0.808 | 0.334 | 0.027 | 0.390 | 0.34–0.44 |
| 2. *K*-means | weighted Euclidean, layer 25 | 0.785 | 0.314 | 0.019 | 0.373 | 0.33–0.42 |
| 3. SWE | whitened, layer 23 | 0.833 | 0.393 | 0.032 | 0.419 | 0.37–0.46 |
| 4. DTW | Euclidean, per step, layer 28 | 0.878 | 0.456 | 0.040 | 0.458 | 0.41–0.50 |

**Figure 2:**
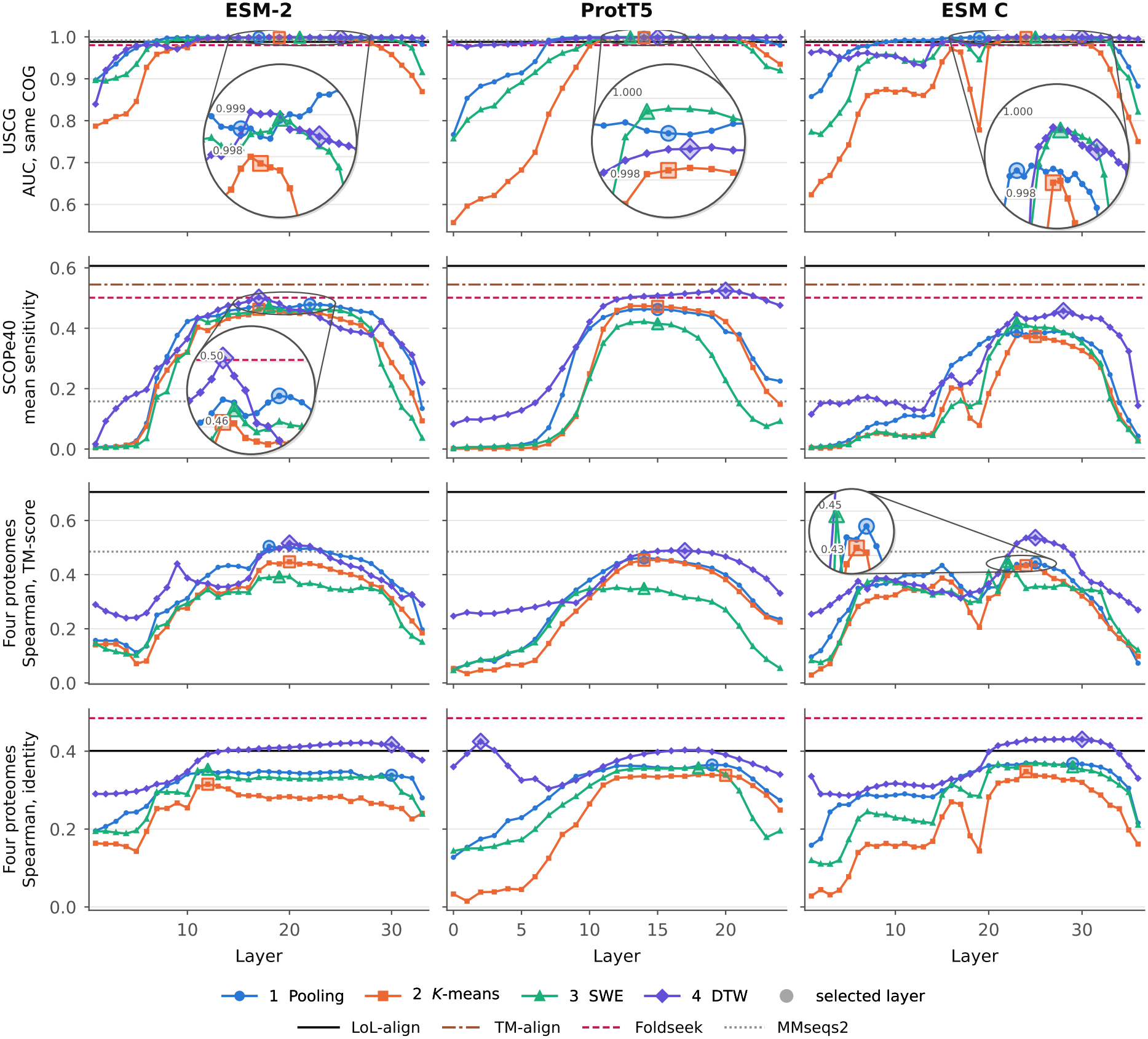
Each aggregation level at every layer of the three models. Columns: models. Rows, from top to bottom: AUC separating pairs of the same COG from pairs of different COGs on the single-copy genes (60 held-out COGs); mean sensitivity up to the first false positive over the family, superfamily and fold levels on SCOPe40 (1 533 held-out queries); Spearman correlation with the Foldseek TM-score and with MMseqs2 identity on the four proteomes (held-out half). At each layer (normalised hidden states), the variant of each level is chosen on the tuning half of the dataset of the row and the value is that of its held-out half. The last point of each curve is the final layer, and the large semi-transparent marker the layer selected on the tuning half (best layer). Round magnifiers enlarge the circled region, around selected layers that lie close together. Horizontal lines: search tools; on the four proteomes, MMseqs2 identity is compared with the TM-score and the Foldseek TM-score with identity, and TM-align was run on SCOPe40 only. Supplementary Figure S1 and Table S1 give the values at the final and best layers level by level, and Supplementary Figure S2 adds the raw hidden states.

### 4.2 SCOPe40: homology search

Table 2 and Figure 2 (second row) compare the four levels on SCOPe40. A single embedding-based measure approaches the level of the structural search tools: DTW on ProtT5 embeddings, with the cosine similarity and the score per step, has a mean sensitivity of 0.48, close to that of Foldseek (0.50) but below TM-align (0.55) and LoL-align (0.61). It exceeds Foldseek at the family level (0.89 against 0.88) and is below it at the fold level (0.05 against 0.11). With ESM-2 and ESM C, the selected DTW variant reaches 0.22 and 0.14, with the Euclidean similarity and the total score. Without alignment, no measure exceeds 0.23 (max pooling of ProtT5 after PCA), and with ESM C none exceeds 0.04, far below MMseqs2 (0.16).

The precision-recall curves, over all queries, lead to the same conclusions (Figure 3). At the family level, DTW on ProtT5 keeps a precision close to 1 up to a higher recall than every search tool, and at the superfamily level its curve follows those of LoL-align and TM-align up to a recall of about 0.5, with a larger area than Foldseek (0.63 against 0.50). At the fold level, where similarity is purely structural, its curve remains below those of Foldseek and of the structural aligners. Across most of the methods and levels, the sensitivity up to the first false positive follows the area under the curve, so that the two criteria rank the methods in the same way.

**Figure 3:**
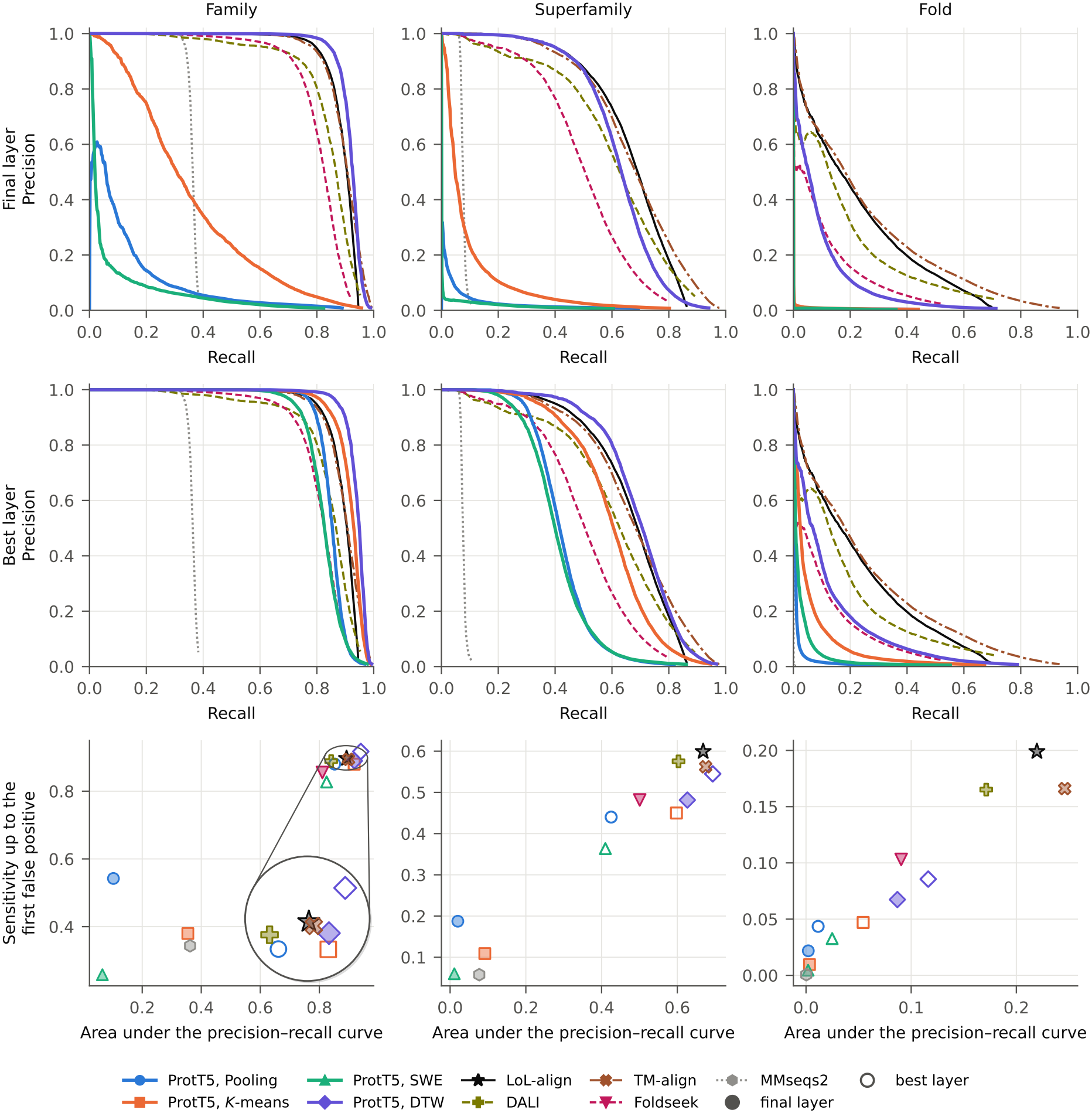
Homology search on SCOPe40 with ProtT5 embeddings, all queries, after Fig. 2b–c of the LoL-align article [23]. Top and middle: precision against recall, all query-target pairs ranked together by score, at the family, superfamily and fold levels, for the variant (and layer) of each level chosen on the tuning queries, at the final layer (top) and at the best layer (middle) (Table 2) and the search tools. Unlike Table 2, curves, areas and sensitivities are computed over all queries. Bottom: sensitivity up to the first false positive against the area under the precision-recall curve, at the final layer (filled markers) and at the best layer (open markers); at the family level, a round magnifier enlarges the circled cluster of the best methods. For the embedding-based measures, TM-align and DALI, only the 2 000 best targets of each query are kept, which limits the maximal recall at the fold level.

With ESM-2 and ESM C, DTW with the cosine similarity and the score per step, which gives the best result for ProtT5, stays at 0.03 on SCOPe40: at their final layer, the cosine similarity between residues of ESM-2 and ESM C carries little information about homology.

On SCOPe40, *K*-means centroids and frozen SWE descriptors do not improve on average pooling: their selected variants reach 0.15 and 0.09 with ProtT5, against 0.23 for the selected pooled vector, and they also stay below pooling with ESM-2 and ESM C.

### 4.3 Four proteomes: agreement with structure and sequence

On the four proteomes (Figure 2, last two rows, held-out half), DTW agrees best with the TM-score for every model, although at a modest level: its selected variant reaches 0.33 with ProtT5 and 0.27 to 0.29 with ESM-2 and ESM C, against 0.07 to 0.24 for pooled vectors. DTW on ProtT5 also separates the pairs with a TM-score above 0.5 from random pairs with an AUC of 0.92, the highest of all embedding-based measures at the final layer, whereas pooled vectors reach 0.83 at most. With the TM-score, the *K*-means and SWE levels are slightly above pooling for ESM C only (0.10 and 0.12, against 0.07), but neither approaches DTW.

With sequence identity, the selected DTW variant, the total score for the three models, reaches 0.33 to 0.38 depending on the model, close to LoL-align (0.40), while the other levels stay below 0.29.

### 4.4 Choice of the layer

Reading the embeddings from the final layer, as is usual, is not the best choice for any level (Figure 2). On SCOPe40, all levels peak in the second half of the model and drop over its last layers, so that at its best layer each level reaches a mean sensitivity of 0.37 to 0.53, against 0.03 to 0.48 at the final layer (held-out queries). On every dataset, the variants rank almost identically on the two halves (Spearman 0.98 to 0.99), and the held-out value of the layer chosen on the tuning half is within 0.014 of that of the best held-out layer for every model and level. DTW remains the best level for the three models, at the level of Foldseek with ProtT5 (0.53 against 0.50) and ESM-2 (0.50), but its margin over the other levels falls from 0.09–0.25 at the final layer to 0.02–0.05, and it is also the level that degrades least over the last layers. The other levels gain more from the layer than DTW: with ESM C, SWE even exceeds average pooling at its best layer (0.42 against 0.39), and the whitened variant of SWE, which rescales each principal axis, is the one selected at the best layer of the three models. For homology search and the TM-score, the selected layers fall between about half and four fifths of the depth of each model (layers 17 to 22 of ESM-2, 14 to 20 of ProtT5 and 22 to 28 of ESM C). The four proteomes give the same picture: the selected layer raises the correlation with the TM-score from 0.05–0.33 to 0.35–0.54, DTW remaining first for the three models but still far below LoL-align (0.71), and with sequence identity DTW reaches 0.42 to 0.43, slightly above LoL-align (0.40), while the other levels stay below 0.37, so that DTW at the final layer (0.33 to 0.38) is already about as good as the other levels at their best layer; for ProtT5, the layer chosen for identity is the second one. On the single-copy genes, every level separates the COGs almost perfectly over a wide range of intermediate layers, so that this floor test only distinguishes the first and the last layers.

Figure 4 compares the two choices with average pooling at the final layer, the usual practice. Moving average pooling to its best layer improves it as much as replacing it with the best level at the final layer: it multiplies the mean sensitivity on SCOPe40 by 2.1 to 12.1 (gains of 0.25 to 0.36) and the correlation with the TM-score by 2.0 to 6.1 (0.23 to 0.37), against 1.6 to 4.5 (0.09 to 0.26) and 1.4 to 3.7 (0.09 to 0.20) for the change of level. With sequence identity, the two factors are similar (1.2 to 2.2), and combining both choices gives the largest improvement everywhere except on the single-copy genes, where every strategy reaches the ceiling. When the units of each half are resampled with replacement, the three gains stay positive in every resample, on every dataset and criterion, except the level-only gain of ProtT5 with sequence identity (negative or zero in 1.3% of resamples; 1 000 000 resamples of the folds of SCOPe40, 1 000 resamples of the other datasets; Supplementary Figure S3).

**Figure 4:**
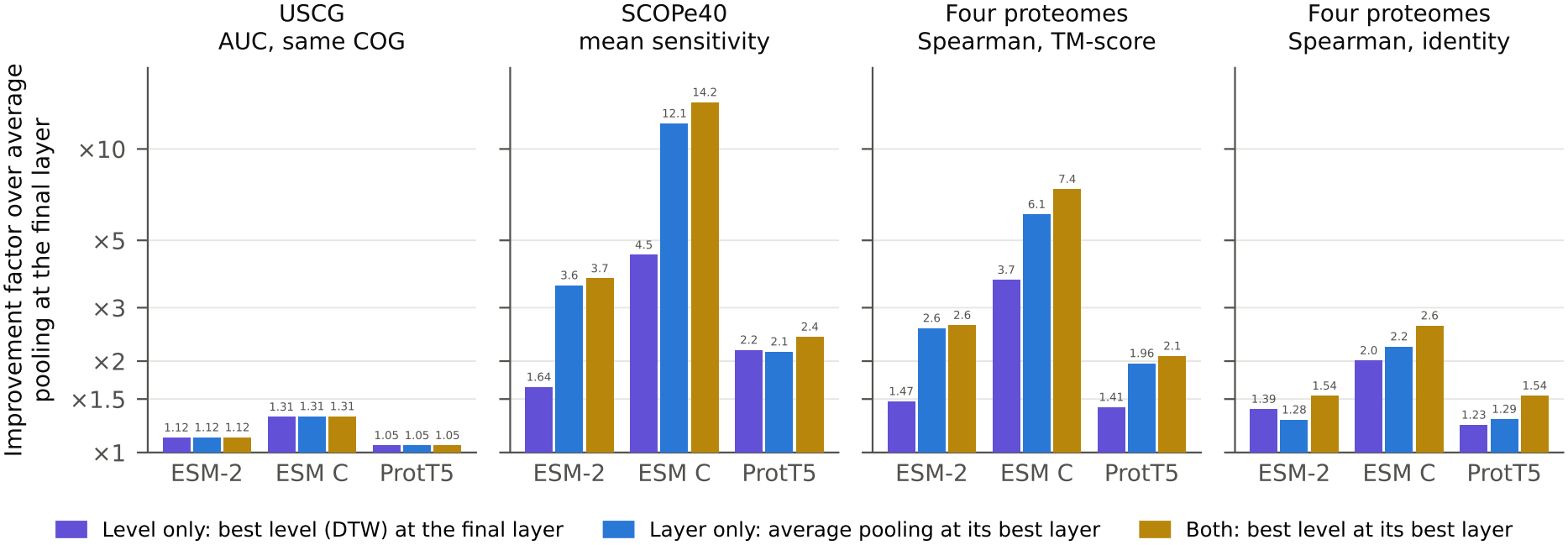
Improvement factor over the usual practice, average pooling at the final layer. Ratio, on the held-out half of each dataset, between three strategies and average pooling at the final layer: changing only the aggregation level at the final layer (best of the four levels, DTW in every panel), changing only the layer from which average pooling reads the embeddings, and changing both. Levels, variants and layers are chosen on the tuning half. A factor of 1 means no improvement; all panels share one logarithmic scale. On the single-copy genes, the three factors are equal because every strategy reaches an AUC close to 1.

### 4.5 Computational cost

Table 3 gives the order of the cost of each model and level on SCOPe40. Computing the embeddings takes 1 to 4 minutes per model on one GPU, and ProtT5, whose encoder has about twice as many parameters as the two other models, needs more than twice as much GPU memory. The representations of the first three levels take a few tens to a few hundreds of megabytes for the whole dataset, and searching all pairs with them takes about 4 minutes for pooling and 9 to 12 minutes for *K*-means and SWE on 16 CPU cores, most of this time going into the computation of the centroids and descriptors. DTW instead keeps the embeddings of all residues, 30 to 100 times more memory than the first three levels, costs *O*(*nmp*) per pair and takes 13 to 16 minutes on one GPU. Since levels 1 to 3 run on CPU and DTW on GPU, these times compare implementations as much as methods, and the number of floating-point operations gives a fairer comparison (Supplementary Table S5): on SCOPe40, DTW needs 2.4 to 3.0 × 10^15^ operations, about as many as the forward pass of the model and 6 000 times more than pooled vectors (4 to 5×10^11^), *K*-means and SWE lying in between (1 to 2.4 × 10^12^).

**Table 3:** Order of the computational cost on SCOPe40 (11 211 domains, 1.95 million residues; 3 566 queries, 40 million pairs), final layer. Representation size: whole dataset, pooled vectors, centroids and SWE descriptors in single precision, residue embeddings in half precision. All-against-all time: computation of the representations and of all the variants of the level, in one job with one L40S GPU and 16 CPU cores: levels 1 to 3 on the CPU cores (peak memory 17 to 19 GB), level 4 on the GPU (peak GPU memory 5.4 to 6.7 GB). ^a^Pass writing four layers (33 to 36).

|  | Per protein or pair | ESM-2 | ProtT5 | ESM C |
|---|---|---|---|---|
| *Embeddings (one pass of the model, one L40S GPU)* |  |  |  |  |
| Parameters |  | 650 M | 1.2 B | 600 M |
| Dimension | *p* | 1 280 | 1 024 | 1 152 |
| Peak GPU memory |  | 4.2 GB | 10.6 GB | 4.9 GB |
| Time |  | 1.0 min | 1.5 min | 4.0 min<sup>*a*</sup> |
| *Representation size* |  |  |  |  |
| 1. Pooling | *p* | 57 MB | 46 MB | 52 MB |
| 2. *K*-means | *K*(*p* + 1) | 172 MB | 138 MB | 155 MB |
| 3. SWE | *LM* | 46 MB | 46 MB | 46 MB |
| 4. DTW | *np* | 5.0 GB | 4.0 GB | 4.5 GB |
| *All-against-all time* |  |  |  |  |
| 1. Pooling | *O*(*p*) | 4.3 min | 3.7 min | 4.3 min |
| 2. *K*-means | *O*(*K*<sup>2</sup>*p*) | 11.8 min | 8.9 min | 10.1 min |
| 3. SWE | *O*(*LM*) | 9.2 min | 9.6 min | 9.5 min |
| 4. DTW | *O*(*nmp*) | 13.4 min | 16.4 min | 14.1 min |

Figure 5 places these costs against the sensitivity of each level. DTW is about three times as long as pooling, embeddings included, and is the only level that approaches the sensitivity of Foldseek, with ProtT5. Even though the compute time of the embedding-based measures varies by a factor of less than four in our calculations, DTW was computed on a GPU, so it is in fact far more expensive in computing resources than the other methods. Across these measures, the sensitivity ranges from 0.03 to 0.48, so the choice of the model strongly affects the choice of the measure and has to be balanced against the cost. Reading the embeddings from the best layer costs nothing more, since one pass of the model gives every layer, and brings pooled vectors within 0.07 of DTW. The search tools are shown only as references, since their compute times, from 4 seconds for MMseqs2 to 18 minutes for Foldseek in TM-align mode, leave out the prediction of the structures that they require, and since the aim of the embedding-based measures is less to replace them than to compare proteins where only their sequences and a language model are at hand.

**Figure 5:**
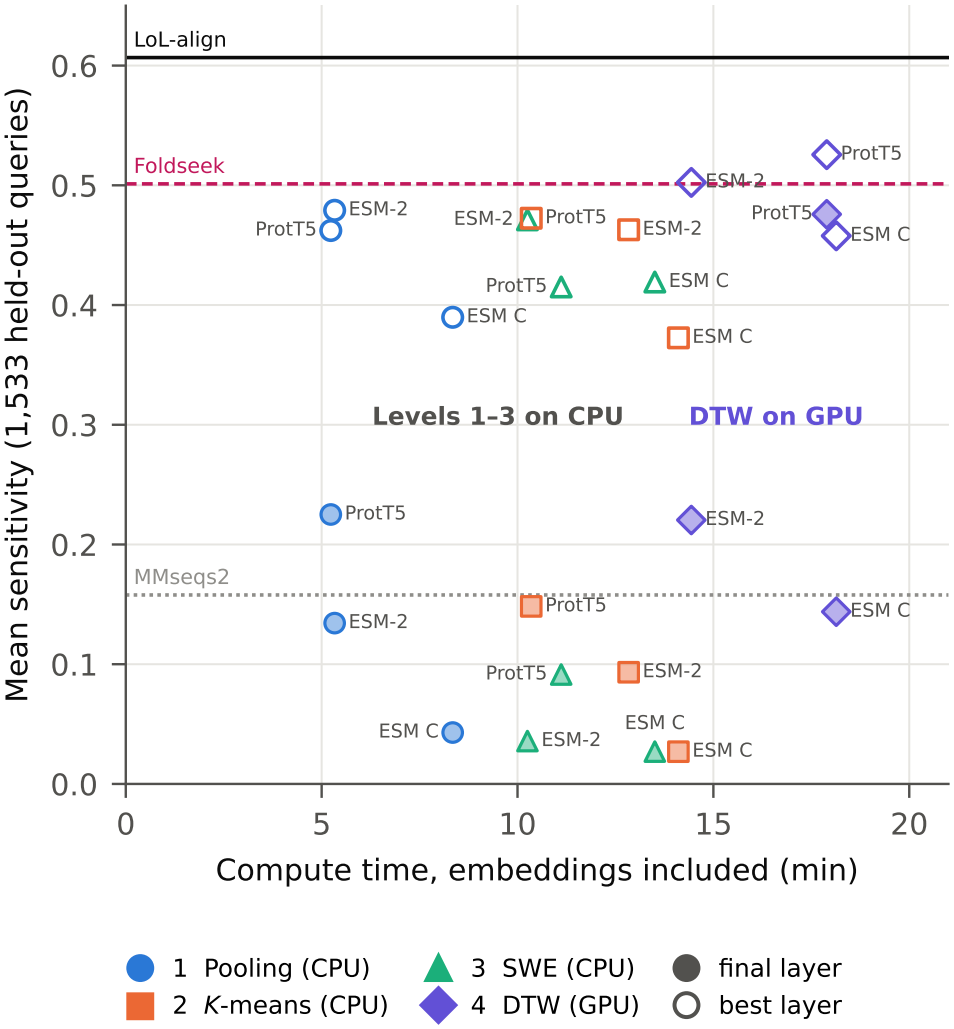
Mean sensitivity on SCOPe40 (held-out queries, Table 2) against the compute time of the all-against-all search, at the final layer (filled markers) and at the best layer chosen on the tuning queries (open markers, normalised hidden states). Time: one pass of the model over the 11 211 domains (ESM C: pass writing four layers) plus the computation of all the variants of the level (hardware of Table 3), shown with the selected variant of each level and model; the time measured at the final layer is used for both markers, since one pass of the model gives every layer. CPU and GPU times are not directly comparable (Section 4.5). Horizontal lines: mean sensitivity of LoL-align, Foldseek and MMseqs2, given as references only, without their compute time.

## 5 Discussion

This study compared aggregation methods and, as a second question, the layer from which the embeddings are read but the layer turned out to matter at least as much.

When the final layer of the model is used, the results partly support the hierarchy set out above: only DTW, which takes residue order into account, improves the scores, whereas the methods based on *K*-means or SWE do not improve them compared with average pooling. At an intermediate layer, this hierarchy almost flattens. The gain from choosing the layer is as large as, or larger than, the gain from choosing the aggregation method. This holds for all three models on SCOPe40 and with the TM-score. With sequence identity, the two gains are about equal (Figure 4).

At the final layer, the benefit of residue order depends on the test: separating unrelated gene families requires little more than the mean, whereas ranking homologues requires residue order. At the best layer, however, the mean vector, the three *K*-means centroids and SWE carry almost the same information. The weakness of these methods at the final layer therefore seems to stem from the geometry of the last layers rather than from the methods themselves.

In ESM-2 and ESM C, part of this loss reflects a final-layer geometry in which a few dimensions carry a large share of the variance across proteins but little homology information (Supplementary Figure S4). These high-variance directions already degrade average pooling. Removing the leading principal components recovers part of its sensitivity, and penalise frozen SWE and *K*-means even more, since both rely on the dominant axes of variance. However, it does not occur in ProtT5, whose variance stays evenly spread, and even after removing the leading components, the final layer remains below the best layer.

Another cause of this loss of information rests on the way PLMs are trained. Since the training objective of a PLM is to predict masked tokens, the intermediate layers probably produce latent representations of the proteins that contain diverse information, from which the last layers of the PLM extract only the information needed for the training objective, that is, token prediction. This specialisation of the last layers agrees with other studies showing that structural and functional information peaks at intermediate layers [10, 12, 27], and with the layer profile reported for the ESM C 3B model [3]. The drop in the last layers matters for the alignment methods that use them; this is probably why ARIES has to concatenate the outputs of the last nine layers of ESM-2 to obtain sufficient homology information [7]. On SCOPe40, all of these layers lie after the peak for every classification level. They also include the final layers, where sensitivity drops most.

Keeping residue order comes at a cost in memory and computation (Section 4.5). Pooled vectors extracted from a well-chosen layer are therefore a sound default whenever fixed-size representations are needed. By contrast, DTW is worth its cost when maximum ranking sensitivity is required, or when the layer cannot be tuned.

Foldseek, LoL-align and the other structural methods require reliable three-dimensional structures, experimental or predicted, which are not always available, whereas embedding-based methods only need the sequence. Their compute times (Supplementary Table S6) do not include obtaining these structures.

Our conclusions hold for three models of moderate size, evaluated without fine-tuning on comparison tasks. Specifically, our benchmark measures agreement with sequence and structure references as well as SCOPe homologue retrieval. It does not test functional annotation transfer or downstream tasks where pooled vectors feed a trained model, for which the optimal layer may differ. Finally, we selected the best layer on half of each dataset, which a user without labelled data cannot do. However, the layers selected for homology search and for the TM-score fall in the same region of each model (Section 4.4), suggesting a default.

Our results yield a simple recipe for comparing proteins with a protein language model without fine-tuning. First, extract residue embeddings from an intermediate layer rather than the last; this improves every aggregation method at no extra cost. Next, average the embeddings for a compact representation, or align them with DTW for maximum sensitivity. At the best layer of ProtT5 or ESM-2, selected on half of the data, DTW matches Foldseek’s sensitivity on SCOPe40 while relying solely on sequence rather than structure.

## Use of artificial intelligence

Artificial intelligence was used in several ways in this work: Claude Code (Anthropic), with the Claude Opus 5.5 model, after a first version with Codex (OpenAI), wrote all the code of the study, helped to translate and correct the manuscript, and was used to produce the figures. We designed the study: the research question, the methods compared, the models, the datasets and the evaluation protocol (details in Supplementary Section S8).

## Data availability

The code of the benchmark and the input data of the three datasets (proteins, pairs with the reference values of the search tools, tuning and held-out halves) are available at https://github.com/HugoBrtn/plm-aggregation-benchmark; it recomputes the embeddings at every layer, the four levels and the result tables. Protein sequences and structures come from UniProt and the AlphaFold Protein Structure Database.

## Acknowledgments

We thank David Vallenet and Alexandra Calteau, our partners in the PanGAIMiX project, for discussions that helped shape this study. We are also grateful to Felix Laplante for suggesting that we look into dynamic time warping.

## CRediT authorship contribution statement

**Hugo Breton:** Methodology, Software, Investigation, Formal analysis, Writing – original draft. **Marie Szafranski:** Methodology, Supervision, Writing – review & editing. **Guillaume Gautreau:** Methodology, Supervision, Writing – review & editing. **Christophe Ambroise:** Methodology, Supervision, Writing – review & editing.

