## Supplementary for "Pooling and layer choice in protein language models: a case study on homology"


All values are those of the held-out half of each dataset; variants and layers (normalised hidden states) are chosen on the tuning half, as in the main text.

#### S1 Final layer and best layer

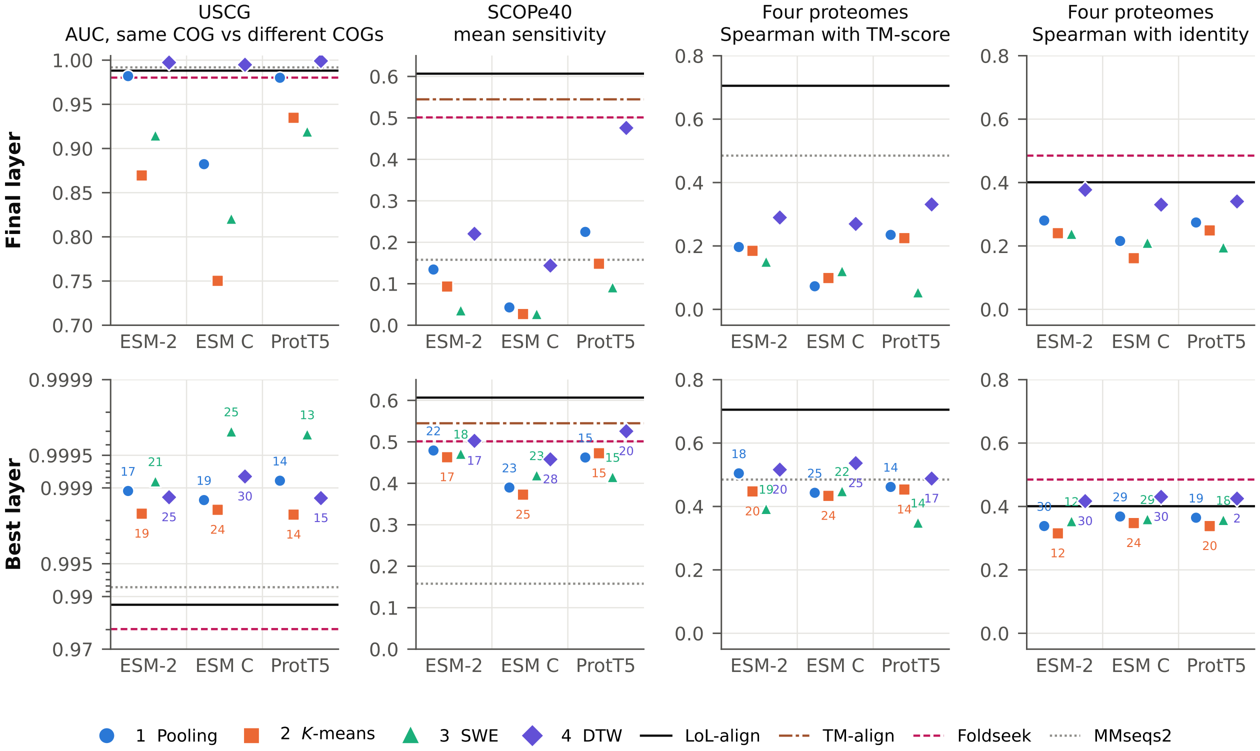



Figure S1: Each aggregation level at the final layer (top) and at the best layer (bottom, layer number beside the marker). USCG: AUC same COG (logit scale at the best layer); SCOPe40: mean sensitivity up to the first false positive; four proteomes: Spearman correlation with the TM-score and with sequence identity. Horizontal lines: search tools, and on the last two panels the agreement between the two references.

Table S1: Values of Figure S1, best layer in parentheses. MMseqs2 (TM-score) and Foldseek (identity): agreement between the two references.

| | USCG | | SCOPe40 | | TM-score | | Identity | |
|---|---|---|---|---|---|---|---|---|
| Level | final | best | final | best | final | best | final | best |
| *ESM-2 (33 layers)* | | | | | | | | |
| 1. Pooling | 0.9819 | 0.9989 (17) | 0.134 | 0.479 (22) | 0.197 | 0.504 (18) | 0.280 | 0.338 (30) |
| 2. $K$-means | 0.8695 | 0.9983 (19) | 0.093 | 0.463 (17) | 0.185 | 0.447 (20) | 0.240 | 0.315 (12) |
| 3. SWE | 0.9147 | 0.9991 (21) | 0.036 | 0.471 (18) | 0.150 | 0.392 (19) | 0.238 | 0.354 (12) |
| 4. DTW | 0.9973 | 0.9988 (25) | 0.220 | 0.502 (17) | 0.290 | 0.516 (20) | 0.377 | 0.417 (30) |
| *ProtT5 (24 layers)* | | | | | | | | |
| 1. Pooling | 0.9800 | 0.9991 (14) | 0.225 | 0.462 (15) | 0.235 | 0.462 (14) | 0.274 | 0.365 (19) |
| 2. $K$-means | 0.9348 | 0.9982 (14) | 0.148 | 0.472 (15) | 0.225 | 0.453 (14) | 0.249 | 0.338 (20) |
| 3. SWE | 0.9192 | 0.9997 (13) | 0.091 | 0.415 (15) | 0.054 | 0.349 (14) | 0.195 | 0.357 (18) |
| 4. DTW | 0.9991 | 0.9988 (15) | 0.476 | 0.526 (20) | 0.331 | 0.488 (17) | 0.340 | 0.425 (2) |
| *ESM C (36 layers)* | | | | | | | | |
| 1. Pooling | 0.8823 | 0.9987 (19) | 0.043 | 0.390 (23) | 0.073 | 0.443 (25) | 0.216 | 0.368 (29) |
| 2. $K$-means | 0.7502 | 0.9984 (24) | 0.027 | 0.373 (25) | 0.099 | 0.433 (24) | 0.161 | 0.348 (24) |
| 3. SWE | 0.8205 | 0.9997 (25) | 0.027 | 0.419 (23) | 0.121 | 0.448 (22) | 0.210 | 0.360 (29) |
| 4. DTW | 0.9948 | 0.9992 (30) | 0.144 | 0.458 (28) | 0.269 | 0.537 (25) | 0.330 | 0.430 (30) |
| LoL-align | 0.9881 | | 0.607 | | 0.705 | | 0.401 | |
| Foldseek | 0.9802 | | 0.501 | | – | | 0.485 | |
| MMseqs2 | 0.9918 | | 0.158 | | 0.485 | | – | |

### S2 Raw hidden states

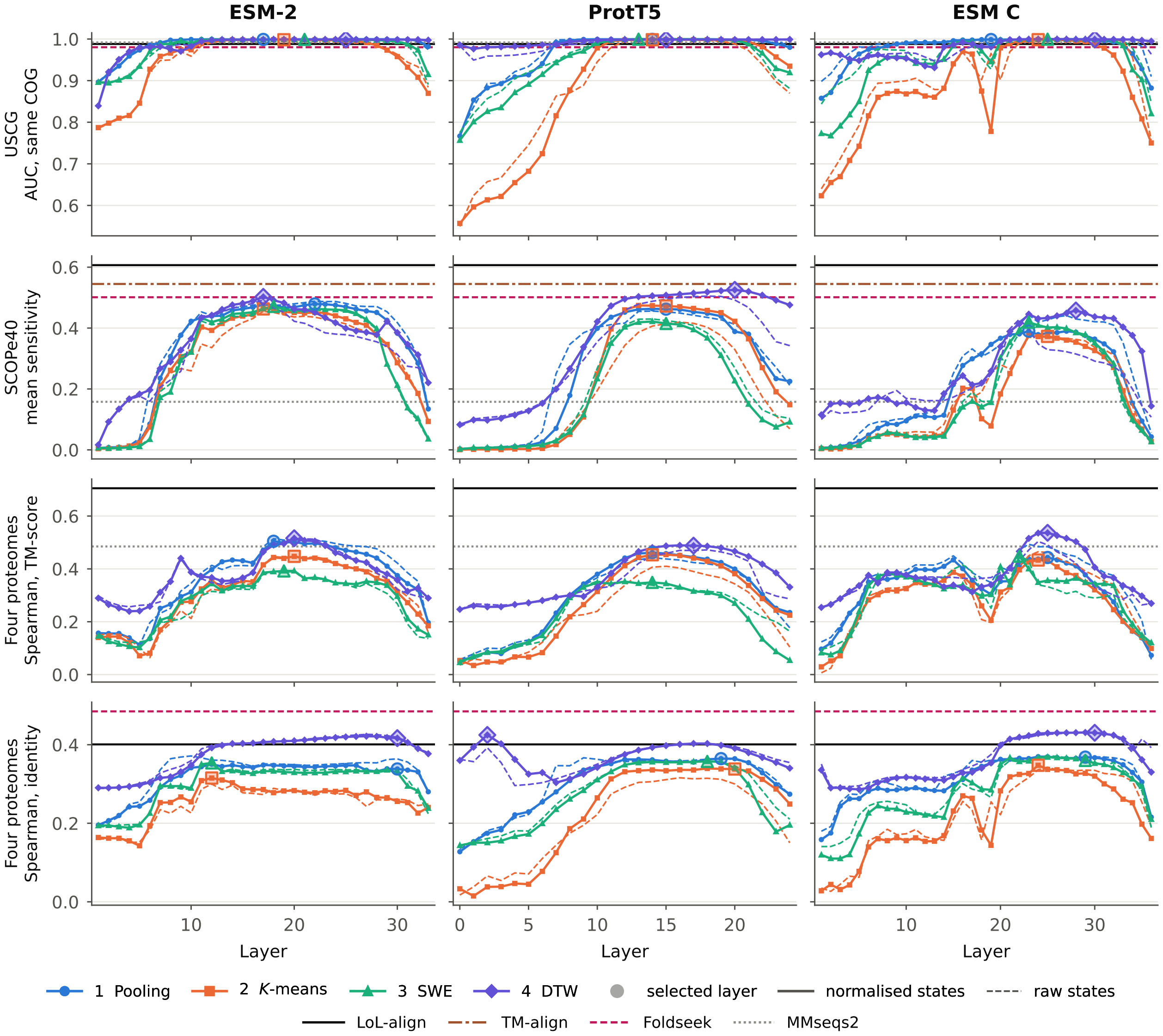



Figure S2: Figure 2 of the main text with the hidden states before the final normalisation of the model (dashed) added to the normalised ones (solid). Variants are chosen at each layer, separately for the two kinds of states.

### S3 Errors of the floor test on the single-copy genes

All 2 876 401 pairs of the 23 genomes. The error $1 - \text{AUC}$ splits exactly between the pairs of the same COG: the share of a pair is the fraction of pairs of different COGs that score higher (ties for half).

Table S2: Concentration of the error: AUC with all proteins and without the two doubtful ones (C1A8Q6, Q98R67); share of $1 - \mathrm{AUC}$ carried by the 0.1 % and 1 % worst-ranked pairs of the same COG and by C1A8Q6. Top: DTW at the final layer; middle: best measure of each model among the intermediate layers; bottom: tools (pairs without a hit ranked last).

| | AUC | | Share of the error | | |
|---|---|---|---|---|---|
| Measure | all | without two | 0.1 % worst | 1 % worst | C1A8Q6 |
| ESM-2 layer 33, DTW Euclidean per step | 0.9972 | 0.9983 | 0.31 | 0.89 | 0.10 |
| ProtT5 layer 24, DTW Euclidean per step | 0.9972 | 0.9986 | 0.35 | 0.99 | 0.11 |
| ESM C layer 36, DTW Euclidean per step | 0.9957 | 0.9969 | 0.22 | 0.92 | 0.07 |
| ESM-2 layer 21 (raw), average pooling | 0.9996 | 0.9998 | 0.48 | 0.77 | 0.21 |
| ProtT5 layer 14, SWE Euclidean | 0.9997 | 0.9999 | 0.44 | 0.74 | 0.18 |
| ESM C layer 25 (raw), DTW cosine per step | 0.9999 | 0.9999 | 0.54 | 0.67 | 0.25 |
| LoL-align | 0.9917 | 0.9923 | 0.12 | 0.98 | 0.04 |
| Foldseek (TM-score) | 0.9841 | 0.9850 | 0.04 | 0.40 | 0.01 |
| MMseqs2 (E-value) | 0.9951 | 0.9956 | 0.10 | 0.91 | 0.02 |

Table S3: Proteins carrying the most error (mean over the three best measures), chosen greedily, the pairs of each listed protein being removed before the next. Length: ratio to the median of the COG in parentheses. Rank: rank of the first member of the same COG among the 2 398 other proteins.

| | | | | | Rank of the first member of the COG | | | | | |
|---|---|---|---|---|---|---|---|---|---|---|
| Protein | Phylum | COG | Length | Share | ESM-2 | ProtT5 | ESM C | MMseqs2 | LoL-align | Diagnosis |
| C1A8Q6 | Gemmatimonadota | Era | 414 (1.4) | 0.215 | 166 | 303 | 99 | 1 | 736 | annotation |
| Q98R67 | Mycoplasmatota | GrpE | 194 (1.0) | 0.045 | 1 | 24 | 24 | 12 | 37 | doubtful label |
| P9WHJ3 | Actinomycetota | RecA | 790 (2.2) | 0.020 | 11 | 1 | 1 | 1 | 1 | length (intein) |
| Q8KB15 | Chlorobiota | PrfB | 139 (0.4) | 0.017 | 24 | 23 | 59 | 1 | 5 | fragment, paralogue |
| O25847 | Campylobacterota | SecG | 199 (1.9) | 0.014 | 1 | 1 | 1 | 1 | 1 | length |
| P9WGN7 | Actinomycetota | SecE | 161 (2.2) | 0.013 | 1 | 1 | 1 | 1 | 1 | length |
| Q9RS46 | Deinococcota | Rnc | 164 (0.7) | 0.005 | 1 | 1 | 1 | 1 | 1 | partial protein |
| Q9A7K4 | Pseudomonadota | SecG | 211 (2.0) | 0.004 | 1 | 1 | 1 | 1 | 1 | length |

- *Annotation errors.* C1A8Q6 (Era) lacks the GTPase motif and has no full-length homologue in its COG, and Q98R67 (GrpE) is closest to the trigger factors (COG0544) for MMseqs2, LoL-align and two of the models. Both labels come from the eggNOG cross-references of UniProt. Without them, the error of the best measures is halved.
- *Atypical lengths.* An intein in RecA, SecE and SecG twice the median length, two fragments: in a search by query, a member of the COG still comes first.
- *Paralogous COGs.* The pairs of different COGs that score highest are true homologues (Table S4).
- *Tools.* 88 to 90 % of their error comes from pairs of the same COG without a hit.

Table S4: Pairs of different COGs carrying the most error (mean over the three best measures), among 7 140 pairs of COGs.

| Genes | COGs | Protein pairs | Share of the error |
|---|---|---|---|
| PrfA / PrfB | COG0216 / COG1186 | 242 | 0.140 |
| LepA / TypA | COG0481 / COG1217 | 374 | 0.057 |
| IleS / LeuS | COG0060 / COG0495 | 506 | 0.037 |
| MurD / MurC | COG0771 / COG0773 | 340 | 0.019 |
| Era / Der | COG1159 / COG1160 | 414 | 0.010 |
| IleS / MetG | COG0060 / COG0143 | 506 | 0.010 |
| RpoB / RpoC | COG0085 / COG0086 | 462 | 0.010 |
| RsmG / RsmD | COG0357 / COG0742 | 342 | 0.010 |

### S4 Stability of the gains over the tuning split

The gains of Figure 4 of the main text are recomputed on bootstrap resamples of the tuning and held-out halves of the main text: within each half, the units are drawn with replacement, folds for SCOPe40 (1 000 000 resamples), COGs for the single-copy genes and proteins within each species for the four proteomes (1 000 resamples each); a pair is counted as many times as the product of the counts of its two units. For each resample, the level, variant and layer are chosen on the tuning half and the gain is measured on the held-out half. All gains are positive in every resample, except the level-only gain of ProtT5 with sequence identity (negative or zero in 1.3% of resamples).

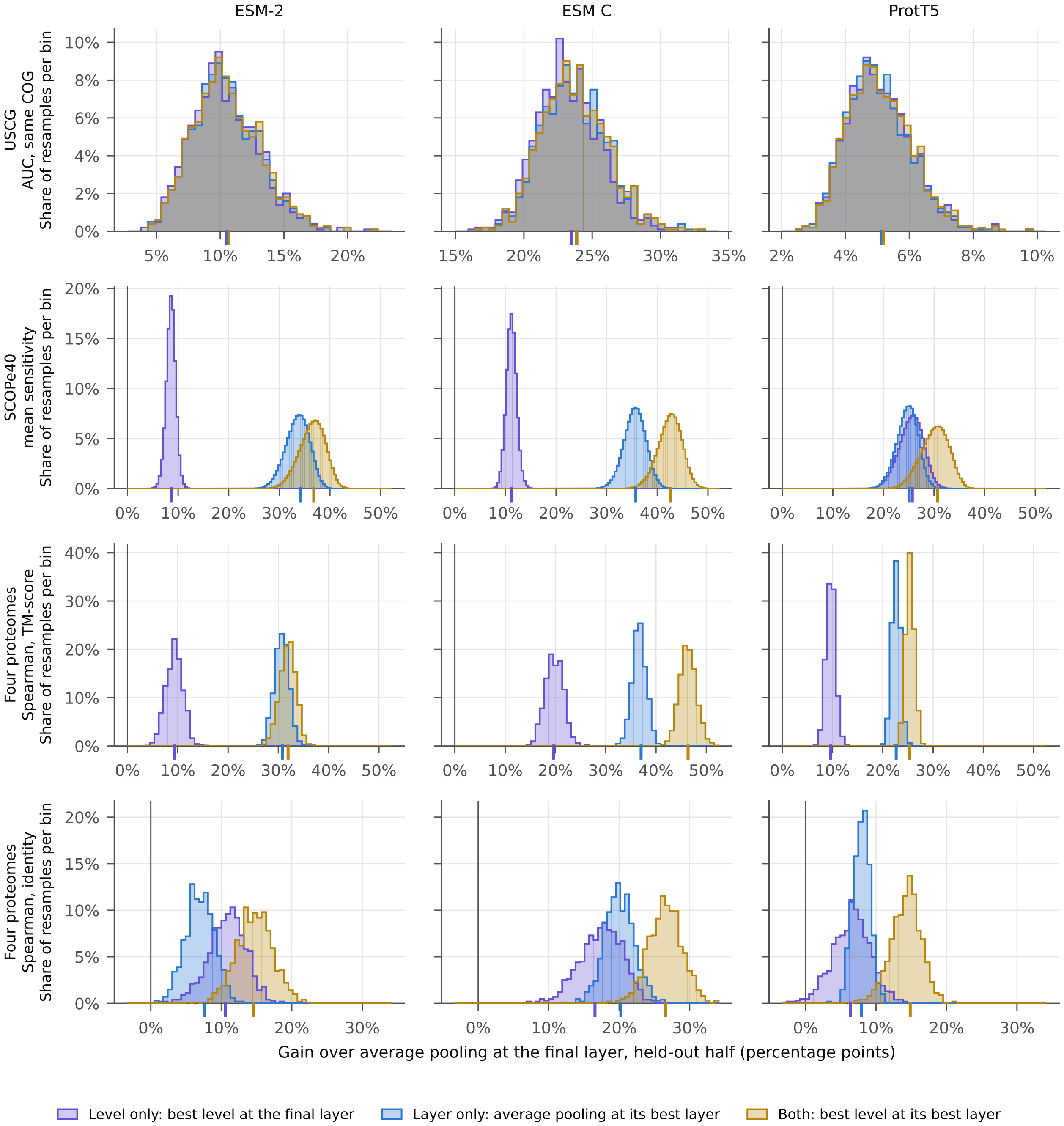


Figure S3: Gains of Figure 4 over bootstrap resamples of the tuning and held-out halves of the main text, in percentage points (AUC or Spearman for the single-copy genes and the four proteomes, mean sensitivity for SCOPe40). Ticks: gains of the main text. Single-copy genes: each panel on its own scale, the three gains being almost equal.

### S5 Floating-point operations

All-against-all search on SCOPe40 (3 566 queries, 11 211 domains, 40 million pairs), final layer, every variant of each level. A multiply-add counts as two operations; counts follow the implementation used.

- *Model*: $2\times$ parameters per residue, plus $4n^2d$ per layer for attention.

- *Pooling*: mean and max, PCA100 of the three pooled vectors, six cosines per pair.
- *$K$-means*: at most 30 iterations per protein, nine centroid products per pair, for distances and for cosines.
- *SWE*: PCA64 on 100 000 residues, projection and sorting, four distances of $64 \times 16$ quantiles per pair.
- *DTW*: one product of the residue embeddings per cell ($2p$), shared by the two similarities, and two dynamic programmes, over all residue pairs.

Table S5: Floating-point operations of the all-against-all search on SCOPe40.

| | ESM-2 | ProtT5 | ESM C |
|---|---|---|---|
| Model (one pass) | $2.6 \times 10^{15}$ | $4.9 \times 10^{15}$ | $2.4 \times 10^{15}$ |
| 1. Pooling | $5.0 \times 10^{11}$ | $4.0 \times 10^{11}$ | $4.5 \times 10^{11}$ |
| 2. $K$-means | $2.4 \times 10^{12}$ | $1.9 \times 10^{12}$ | $2.1 \times 10^{12}$ |
| 3. SWE | $1.1 \times 10^{12}$ | $9.9 \times 10^{11}$ | $1.1 \times 10^{12}$ |
| 4. DTW | $3.0 \times 10^{15}$ | $2.4 \times 10^{15}$ | $2.7 \times 10^{15}$ |

DTW needs about 6 000 times more operations than pooling, as many as the model itself.

### S6 Geometry of the final layer

Average-pooled vectors of the normalised hidden states of the 11 211 SCOPe40 domains, at the final layer and at the layer where average pooling is best on the tuning folds (that of Figure 4 of the main text). The leading principal components are those of the pooled vectors of all domains; removing them is unsupervised and uses no label.

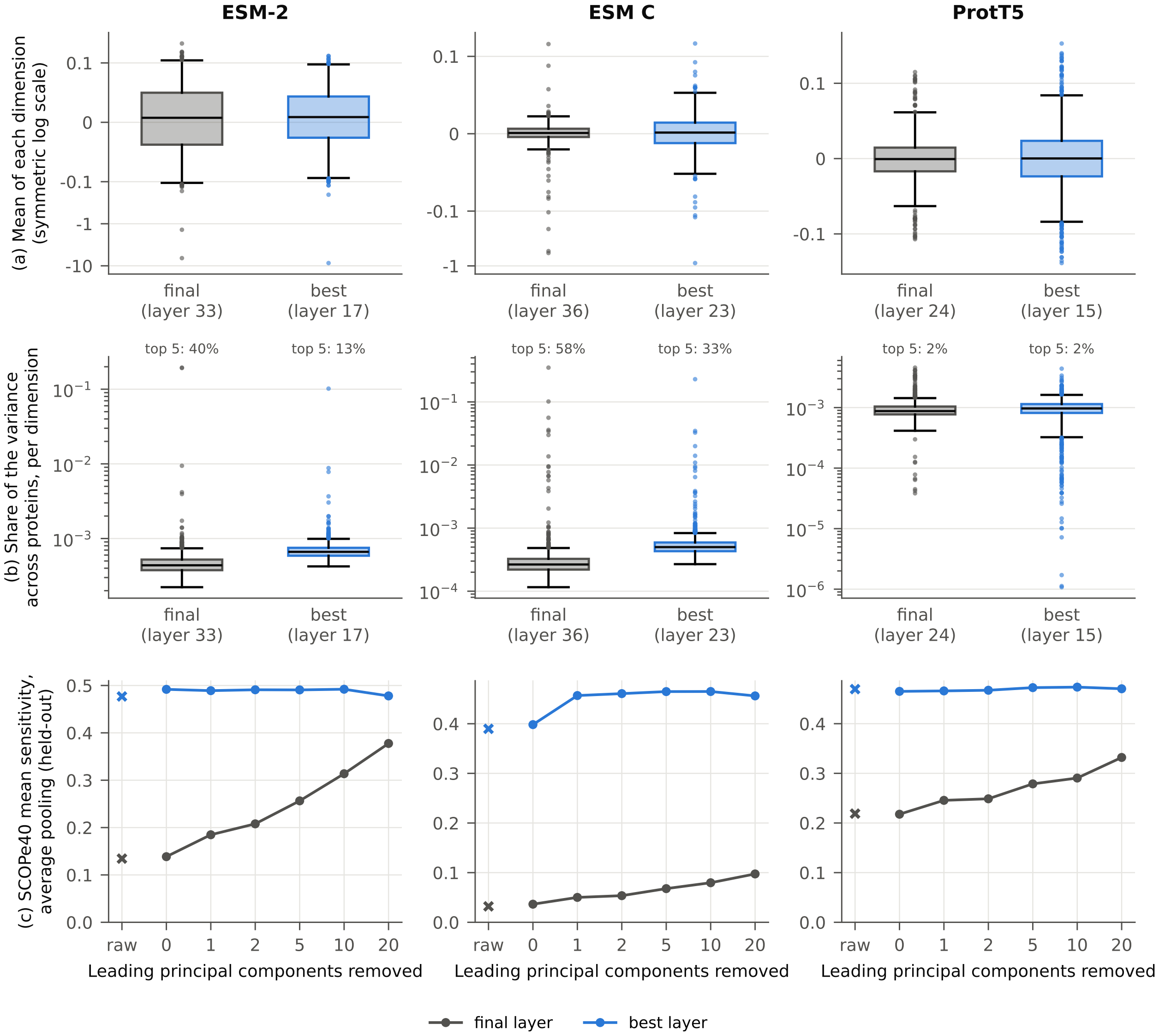


Figure S4: (a) Mean of each dimension, over the residues of each protein and then over the proteins. (b) Variance of each dimension across proteins, as a share of the total variance; above each box, share of the five largest dimensions. (c) Mean sensitivity on SCOPe40 (held-out queries) of the cosine between pooled vectors, plain (*raw*) or after centring and removing the $k$ leading principal components.

At the final layer of ESM-2 and ESM C, a few dimensions carry most of the variance across proteins (five dimensions: 40% and 58%, against 13% and 33% at the best layer), and removing the leading principal components raises the sensitivity of average pooling (from 0.13 to 0.38 for ESM-2 with 20 components, from 0.03 to 0.10 for ESM C), whereas it changes little at the best layer. ProtT5, whose variance is spread over many dimensions at both layers, also gains (from 0.22 to 0.33). Even so, the final layer stays below the best layer.

#### S7 Compute time of the search tools

All-against-all search on SCOPe40 (3 566 queries, 11 211 domains), on 32 CPU cores. The structural tools start from the SCOPe40 structures: their times do not include obtaining or predicting the structures.

Table S6: Compute time of the search tools on SCOPe40, structures excluded.

| Tool | Input | Time |
| --- | --- | ---: |
| MMseqs2 | sequences | 4 s |
| Foldseek | structures | 24 s |
| Foldseek (TM-align mode) | structures | 18.4 min |
| LoL-align | structures | 8.3 min |
| DALI, TM-align | structures | not run (published results) |
| Residue embeddings (one pass of the model) | sequences | 1 to 4 min |
| Embedding-based measures, embeddings included | embeddings | 5 to 18 min |

The embedding-based measures need the residue embeddings, computed on one GPU (L40S) by one pass of each model over the 11 211 domains: 1.0 min for ESM-2, 1.5 min for ProtT5 and 4.0 min for ESM C (pass writing four layers). Their times, as in Figure 5 of the main text, include this pass; the measures then run on CPU (levels 1 to 3, 16 cores) or GPU (DTW).

### S8 Use of artificial intelligence

*This section was written by Claude Code (Anthropic) from the project's working notes and code history, at the authors' request.*

**Models and tools.** The code of the project was first written with Codex (OpenAI). Codex was then replaced by Claude Code, an agent that reads and edits files and runs commands on the authors' machine, with the Claude Opus 5.5 model (`claude-opus-5-5`).

**Experimental design (authors).** The authors set the research question, the four-level hierarchy (pooling, $K$-means, SWE, DTW), the models and the datasets before the benchmark code was written. They also decided, during the study, to use only methods without training, to treat the layer as a control of a protocol run at the final layer, to choose each variant and layer on a tuning half of each dataset and to report the held-out half, and to keep only the frozen SWE on principal axes.

**Tasks delegated to the AI.** (i) *Code*: all of the code was generated by AI on the authors' instructions. This includes the public repository, the cluster job scripts, the figure scripts and the checks against earlier runs. The authors ran the jobs on the computing cluster and inspected the outputs. (ii) *Text*: translating into English the passages the authors wrote in French, and correcting the grammar and style of passages written in English without changing their content. (iii) *Figures and tables*: production and layout, following the authors' comments. Every number in the article comes from code outputs, not from text generated by the model.

**Examples of requests (translated from French).**

- *Experimental design*: “Write a report on the methods without training at the final layer (pooling, $K$-means, frozen SWE, simple DTW) against the tools (MMseqs2, Foldseek, TM-align, DALI, LoL-align) on the three datasets.” Another example: “Choose the variant and the layer on a tuning half of each dataset and report the other half; for the four proteomes, split by protein.”
- *Method*: “Add a simple DTW, with the Euclidean and the cosine distances, and keep both scores.”
- *Translation*: “Translate and correct this passage: [French text].”
- *Correction*: “Correct the syntax of the passages. Do not rephrase the sentences, but you may correct style, vocabulary or wording so that they suit a scientific article.”
